# Spatial distribution of FG repeats in the inner ring of the nuclear pore complex studied by molecular dynamics simulations

**DOI:** 10.64898/2026.12.05.771558

**Authors:** Xuyuan Bao, Guanglin Chen, Ding Liu, Zhiyong Zhang

## Abstract

The nuclear pore complex (NPC) mediates selective transport between the nucleus and the cytoplasm. Intrinsically disordered chains containing phenylalanine–glycine (FG) repeats extend into the central channel and contribute to its selective barrier. Some of the FG repeats are tethered to the inner ring of the NPC. Dilation of the ring increases the space available to the FG repeats and changes the spacing between their anchor sites. Although structural models of the NPC locate these sites, the flexibility of the FG repeats makes it difficult to resolve how they occupy the channel and contact each other. We used all-atom molecular dynamics simulations to compare the constricted and the dilated inner-ring models of the human NPC, each containing 128 tethered chains representing four types of FG repeats: the N-terminus of Nup54 (Nup54N), Nup58 (Nup58N), and Nup62 (Nup62N), and the C-terminus of Nup58 (Nup58C). The dilated model exhibits a wider central low-density region than the constricted model, while Nup58N and Nup62N together account for most residues near the pore axis in both models. Nup58N-Nup62N also forms the largest number of interchain contacts. These findings connect the inner-ring geometry with the spatial distribution of the FG repeats, which provide a structural reference for further studies of the nuclear pore barrier.

## 1. Introduction

The nuclear pore complex (NPC) is embedded in the nuclear envelope where the inner and outer nuclear membranes join and provides the principal route for the nucleocytoplasmic transport of proteins, RNA, and their complexes. The NPC exhibits overall eightfold rotational symmetry, with the cytoplasmic and nuclear rings located on opposite sides of the nuclear envelope. Positioned between these two outer rings, the inner ring forms an annular scaffold around the central channel and provides anchor sites for flexible phenylalanine–glycine (FG) repeats.^[1]^

Nucleocytoplasmic transport is selective. Small molecules diffuse readily through nuclear pores, whereas passive passage becomes increasingly restricted as molecular size increases.^[2]^ Specific biomolecular cargoes can cross the pore through interactions between nuclear transport receptors and nucleoporins.^[3]^ Nucleoporins rich in FG repeats, termed FG nucleoporins, are important components of the selective barrier. Their FG repeats are intrinsically disordered and lack a stable overall fold, and individual chains can interconvert among multiple conformations.^[4]^ Several models have been proposed to explain the organization of the FG barrier and the mechanisms underlying its selectivity.^[5]^ The polymer brush model emphasizes the entropic repulsion that arises when nonbinding biomolecules enter the brush layer and restrict the conformational freedom of tethered FG repeats.^[6]^ The selective phase model emphasizes a dynamic network maintained by weak cohesive interactions among FG repeats.^[7]^ Based on differences in the conformational and cohesive properties of FG repeats, the forest model proposes that compact and extended FG repeats together form a spatially heterogeneous arrangement within the pore.^[8]^

FG nucleoporins occupy different positions along the nucleocytoplasmic transport pathway. In the human NPC, Nup358 and Nup214 are located predominantly on the cytoplasmic side, Nup153 is associated with the nuclear basket, and the FG components of the central channel include Nup98, Nup54, Nup58, and Nup62.^[1]^ The relative positions of FG repeats within the pore influence how readily they can approach and contact each other. Nup54, Nup58, and Nup62 assemble through their ordered regions into a heterotrimer that forms the channel subcomplex of the inner ring. Nup93 binds both this heterotrimer and either Nup188 or Nup205 in the inner-ring scaffold, attaching the heterotrimer to the pore-facing side of the scaffold.^[1,9]^ These heterotrimers position FG repeats at the pore-facing surface of the inner ring. The human Nup54 and Nup62 sequences contain FG repeats in their *N*-terminal regions, and Nup58 contains FG repeats in both terminal regions. Acute degradation of Nup62 during mitosis in human cells disrupts assembly of the central channel subcomplex and impairs subsequent nuclear import.^[10]^ This finding indicates that channel assembly involving Nup62 is closely associated with normal nuclear import.

Experiments have also shown that the inner-ring scaffold is structurally dynamic. In situ cryo-electron tomography reveals that nuclear pores in fission yeast constrict under energy depletion or hyperosmotic stress and can dilate again when normal conditions are restored.^[11]^ Integrative structural studies have also provided models of the human NPC in constricted and dilated configurations.^[1]^ In artificial nuclear pores functionalized with Nup62 and Nup153, channel width affects the distribution of FG proteins and barrier permeability.^[12]^ For disordered FG repeats tethered to the inner ring, changes in pore diameter alter both the spacing of scaffold anchor sites for FG repeats and the space available to the FG repeats, potentially affecting chain conformations and interchain contacts.

The conformational and positional variability of disordered FG repeats makes it difficult to obtain well-defined density suitable for atomic modeling in cryo-electron microscopy reconstructions.^[13]^ Molecular dynamics (MD) simulations^[14]^ can sample the conformations of FG repeats with specified sequences under defined spatial constraints and analyze contacts between residues, providing molecular-scale information on the spatial distribution of multiple FG repeats within the pore. For example, Ghavami *et al.* compared different combinations of deletions of FG repeats in multicomponent coarse-grained simulations of the yeast NPC. They have found that the peak density within the pore could not be explained solely by the total amount of FG protein, it also depends on which components are retained.^[15]^ This finding highlights the need to characterize the conformations and contacts of different FG repeats within a multichain environment. All-atom models explicitly represent backbone and side-chain atoms, enabling identification of the specific atoms involved in contacts and their relative positions. For Nup54, Nup58, and Nup62 in the inner ring of the human NPC, multichain all-atom MD simulations can therefore be used to compare the conformations of their disordered FG repeats and contacts within and between chains at the residue level, and to examine differences between the constricted and dilated states.

In this work, we investigate the FG repeats at the *N* termini of Nup54 and Nup62, and the both termini of Nup58. Using the constricted and dilated inner-ring structures, we perform all-atom MD simulations, with the corresponding single-chain simulations as references. By comparing spatial distributions, chain conformations, and residue contacts between the two states, we examine the organization of different FG repeats in a multichain environment and under different inner-ring geometries.

## 2. Materials and methods

### 2.1. Simulation systems and initial conformations

The proteins studied are human Nup54, Nup58, and Nup62, with UniProt accession numbers Q7Z3B4, Q9BVL2, and P37198, respectively. Based on the distribution of FG repeats, predicted structures, and positions within the inner-ring assembly, we selected the *N*-terminal FG repeats of Nup54 (Nup54N), the *N*-terminal FG repeats of Nup58 (Nup58N), the C-terminal FG repeats of Nup58 (Nup58C), and the *N*-terminal FG repeats of Nup62 (Nup62N). Their sequence ranges and compositions are listed in Table 1. The amino acid sequences and tethering residues of the four types of FG repeats are shown in Fig. S1. SPOT-Disorder2 was used to help assess the propensity for intrinsic disorder,^[16]^ and the boundaries of the simulated FG repeats were defined with reference to the local confidence scores of ColabFold predictions.^[17]^

**Table 1.** Sequence composition and anchor sites of the simulated FG repeats.

| **FG repeats** | **Residue range** | **No. of residues** | **No. of Phe residues** | **No. of charged residues** | **Anchor residue** |
|---|---|---|---|---|---|
| Nup54N | 1–106 | 106 | 13 | 1 | Q106<sup>a)</sup> |
| Nup58N | 1–230 | 230 | 14 | 8 | D230 |
| Nup58C | 450–599 | 150 | 12 | 7 | T450 |
| Nup62N | 1–350 | 350 | 23 | 11 | H350 |

<sup>a)</sup> Residues are numbered according to the full-length protein sequences. The Cα atom of each listed residue was restrained.

**Single-chain systems.** For each of the four types of FG repeats, an initial single-chain conformation was obtained by extracting those residues listed in Table 1 from the full-length protein model generated using ColabFold v1.6.1^[17]^. The initial conformations of the four FG repeats are shown in Figs. 1(a)–1(d). Molecular conformations were rendered using VMD^[18]^.

**Fig. 1.**
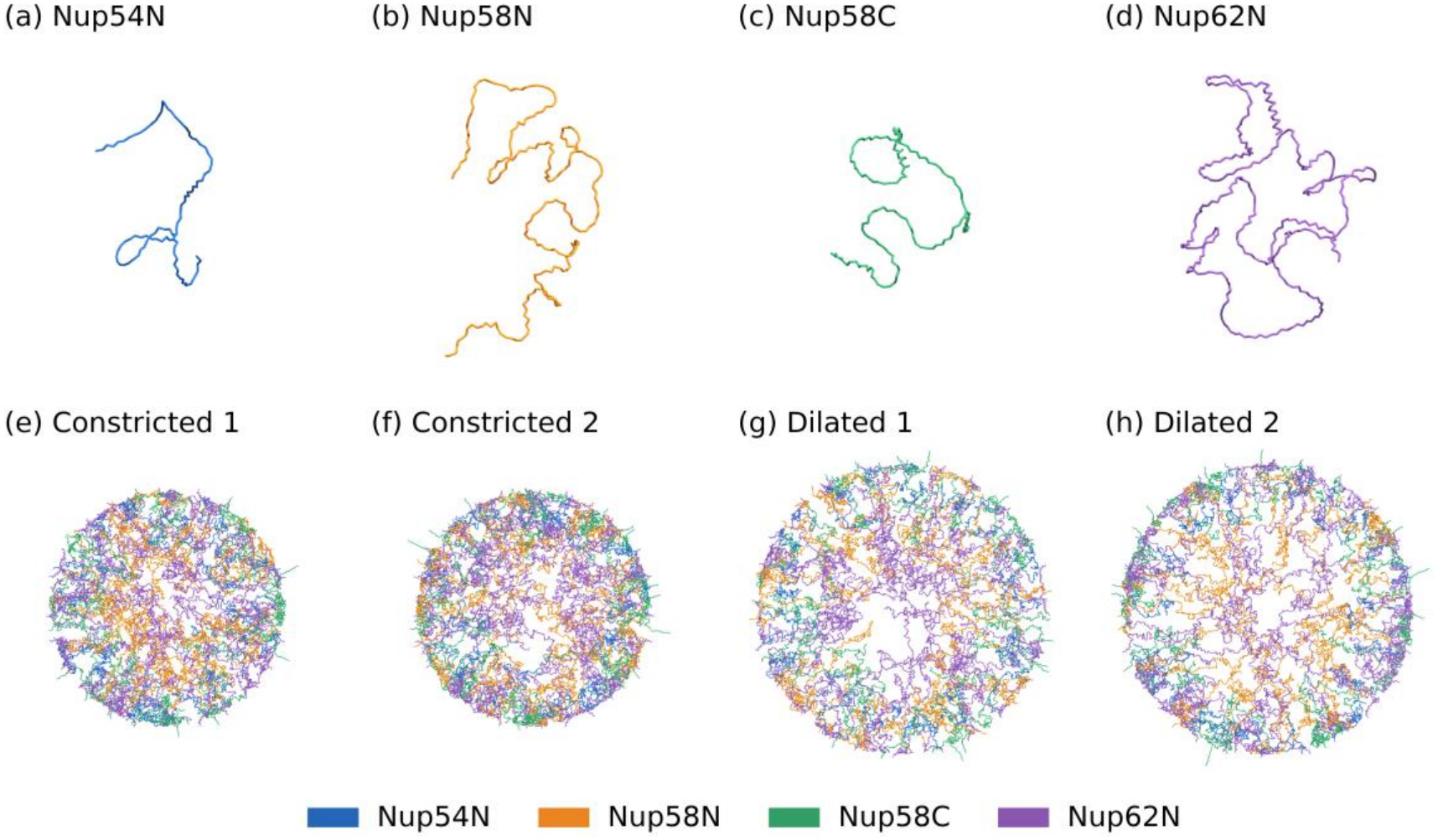
(color online) Initial conformations of the single-chain and multichain systems. (a)–(d) Initial single-chain conformations of Nup54N, Nup58N, Nup58C, and Nup62N, respectively. (e)–(h) Starting conformations for the all-atom production simulations of Constricted 1, Constricted 2, Dilated 1, and Dilated 2, respectively, viewed along the nucleocytoplasmic transport axis. Nup54N, Nup58N, Nup58C, and Nup62N are shown in blue, orange, green, and purple, respectively.

**Multichain systems.** Anchor sites in the multichain models were based on the constricted and dilated inner-ring structures, with PDB entries 7R5K and 7R5J, respectively.^[1]^ IDRWalker^[19]^ was used to generate initial conformations of the FG repeats from each anchor site. Each model contains 32 copies of each of the four types of the FG repeats, giving a total of 128 chains and 26,752 residues. Nup58C is tethered to the scaffold through its *N* terminus, whereas the other three are tethered through their C terminus. Two models were constructed for each of the constricted and the dilated states, giving four multichain models in total.

The initial multichain models were first converted to the Martini 3 coarse-grained representation.^[20]^ After energy minimization, weak lateral restraints were applied to adjust protruding portions of the FG repeats. The restraints used for this adjustment were then removed, and the systems were allowed to relax for a further 50 ns. The models were subsequently backmapped to all-atom structures using Backward and subjected to local relaxation.^[21]^ The starting conformations for all-atom production simulations are shown in Figs. 1(e)–1(h).

### 2.2. Molecular dynamics simulations

**Single-chain simulations.** All-atom MD simulations were performed using GROMACS 2023,^[22]^ with the Amber99SB protein force field,^[23]^ and the OPC4 water model.^[24]^ Each single chain was placed in a rhombic dodecahedral simulation box with a minimum distance of 4 nm between the protein and the box boundary, and the periodic boundary condition was applied. Following solvation, Na⁺ and Cl⁻ ions were added to neutralize the net protein charge and achieve a salt concentration of approximately 0.15 mol L⁻¹. The total numbers of atoms in the Nup54N, Nup58N, Nup58C, and Nup62N single-chain systems are 480,207, 1,475,059, 628,395, and 1,617,266, respectively. Energy minimization using the steepest-descent method was followed by NVT and NPT equilibration. The resulting configuration was used to initiate a 600 ns production simulation in the NPT ensemble with a time step of 2 fs.

The protein and the rest of the system were assigned to separate temperature-coupling groups. The temperature was maintained at 300 K using the V-rescale thermostat with a coupling time constant of 0.1 ps.^[25]^ The pressure was maintained at 1 bar using isotropic Parrinello–Rahman coupling, with a coupling time constant of 20 ps and an isothermal compressibility of 4.5 × 10⁻⁵ bar⁻¹.^[26]^ Covalent bonds involving hydrogen atoms were constrained using LINCS, with an expansion order of 4 and one iteration.^[27]^ Neighbor lists were constructed using the Verlet cutoff scheme. The cutoffs for short-range electrostatic and van der Waals interactions were both set to 1.0 nm, and long-range dispersion corrections were applied to energy and pressure. Long-range electrostatic interactions were treated using the particle mesh Ewald (PME) method, with a real-space relative tolerance of 10⁻⁵, an interpolation order of 4, and a target Fourier grid spacing of 0.16 nm.^[28]^ A harmonic position restraint with a force constant of 1000 kJ mol⁻¹ nm⁻² was applied to the terminal Cα atom specified in Table 1 for each type of the FG repeat. Coordinates were saved every 20 ps during the production simulations.

**Multichain simulations.** After solvation and ion addition, the total numbers of atoms in the Constricted 1, Constricted 2, Dilated 1, and Dilated 2 systems are 8,464,850, 8,788,428, 12,327,888, and 12,165,736, respectively. Production simulations were initiated after NVT and NPT equilibration. The force field, water model, salt concentration, temperature and pressure coupling, time step, and nonbonded interaction settings were the same as those used for the single-chain systems. Harmonic position restraints were retained on the Cα atom at the designated tethered end of each chain (Table 1) to maintain tethering to the inner ring. Flat-bottomed position restraints were applied to the backbone *N*, Cα, C, and O atoms. The lateral restraint radii were 23.8 and 29.8 nm for the constricted and dilated states, respectively. Both states used an axial restraint half-width of 7.0 nm and a force constant of 5.0 kJ mol⁻¹ nm⁻². A 100 ns all-atom production trajectory from each of the four models was used for comparison. Coordinates were saved every 20 ps.

### 2.3. Trajectory processing and sampling

Trajectories were read using MDAnalysis.^[29]^ The analysis windows were 100 ≤ t < 600 ns for all single-chain systems and 0 ≤ t < 100 ns for all multichain systems. Trajectory frames were sampled every 100 ps for analyses, yielding 5,000 frames per single-chain trajectory and 1,000 frames per multichain trajectory. Void analysis was performed on frames sampled every 2 ns. Conformational size was quantified using the Cα radius of gyration (*R*_g_), with equal weight assigned to each Cα atom. Chain-level quantities were averaged with equal weights across the 32 copies of each type of the FG repeat, and state averages were obtained by equally weighting the corresponding results from the two trajectories of the same state.

## 3. Results and discussion

### 3.1. Spatial distribution of FG repeats in the central channel

Top views of the central channel indicate a low-density region near the pore axis in both states. This region occupies a smaller area in the constricted state than in the dilated state (Figs. 2(a)–2(d)). Time-averaged density maps show that the FG repeats near the channel center in the dilated state are concentrated in a relatively thin band around *z* = 0. The thickness of this band along the transport axis gradually increases toward the anchor sites (Figs. 2(e)–2(h)). In coarse-grained simulations of NupX-functionalized nanopores, Fragasso *et al.* observed that increasing pore diameter was accompanied by lower protein density at the center. Their model exhibits a central opening at pore diameters of at least 45 nm.^[30]^ In the present models, which contain multiple types of human inner-ring FG repeats, low-density regions are observed at the both pore diameters (47.6 and 59.6 nm), with a wider central low-density region in the dilated state.

**Fig. 2.**
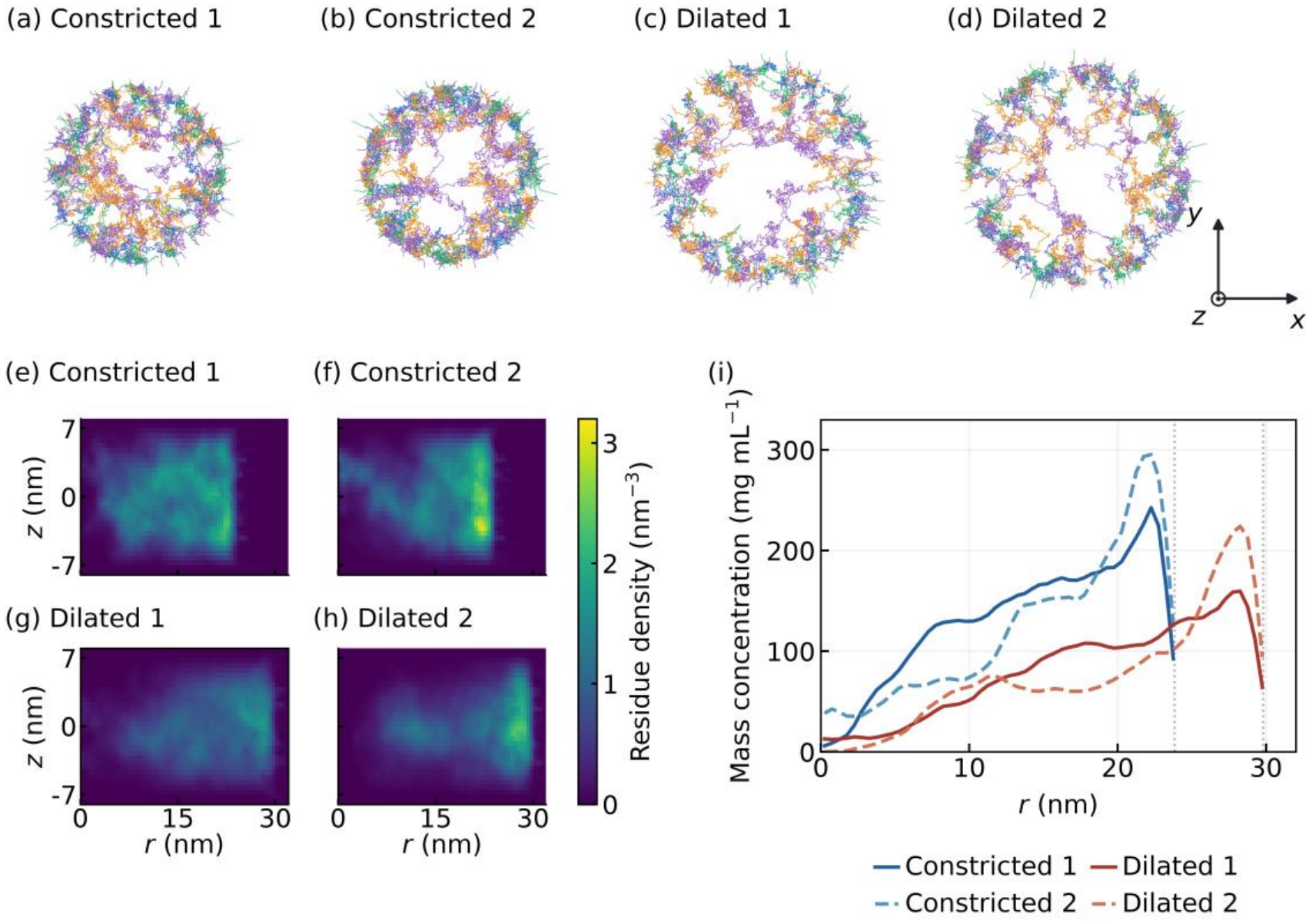
(color online) Spatial distribution of the FG repeats. (a)–(d) Conformations at 75 ns rendered using VMD and viewed along the nucleocytoplasmic transport axis. Positive *z* points toward the viewer. Colors for the types of FG repeats are as in Fig. 1. (e)–(h) Time-averaged residue density *ρ(r,z)*. The *z* axis is parallel to the nucleocytoplasmic transport direction, *z* = 0 denotes the central plane of the inner ring, and *r* is the radial distance from the central-channel axis. Residue counts based on Cα positions are divided by the corresponding cylindrical-shell volumes, using 0.5 nm bins in both the radial and *z* directions. (i) Radial protein mass concentrations averaged over 0–100 ns within −7 ≤ *z* < 7 nm. The total protein atomic mass in each cylindrical shell is divided by the shell volume. Gray dotted lines mark the radius of each state: 23.8 nm for the constricted state and 29.8 nm for the dilated state.

For four types of the FG repeats combined, the peaks in the time-averaged radial protein mass concentration are 243 and 295 mg/mL in Constricted 1 and Constricted 2, and 160 and 224 mg/mL in Dilated 1 and Dilated 2 (Fig. 2(i)). Both dilated-state trajectories exhibit concentration peaks near the anchor sites, with lower peak values than those in the constricted state. Schmidt and Görlich estimate internal protein concentrations of approximately 175–350 mg/mL in condensates formed by FG repeats of several Nup98 homologs.^[31]^ These values are of the same order of magnitude as the radial mass concentration peaks reported here.

A nonoverlap criterion for spherical probes is used to characterize the size dependence of voids between FG repeats.^[32,33]^ For a sphere with diameter of 2 nm, the time-averaged geometrically accessible volume fractions are 32.6% and 36.2% in the two constricted-state trajectories, and 49.5% and 52.3% in the two dilated-state trajectories. At a diameter of 4 nm, the corresponding values are 10.3% and 14.3% in the constricted state and 23.2% and 26.9% in the dilated state (Fig. 3(b)). Across the examined diameter range of 1–6 nm, the dilated state consistently retains a larger geometrically accessible volume fraction.

**Fig. 3.**
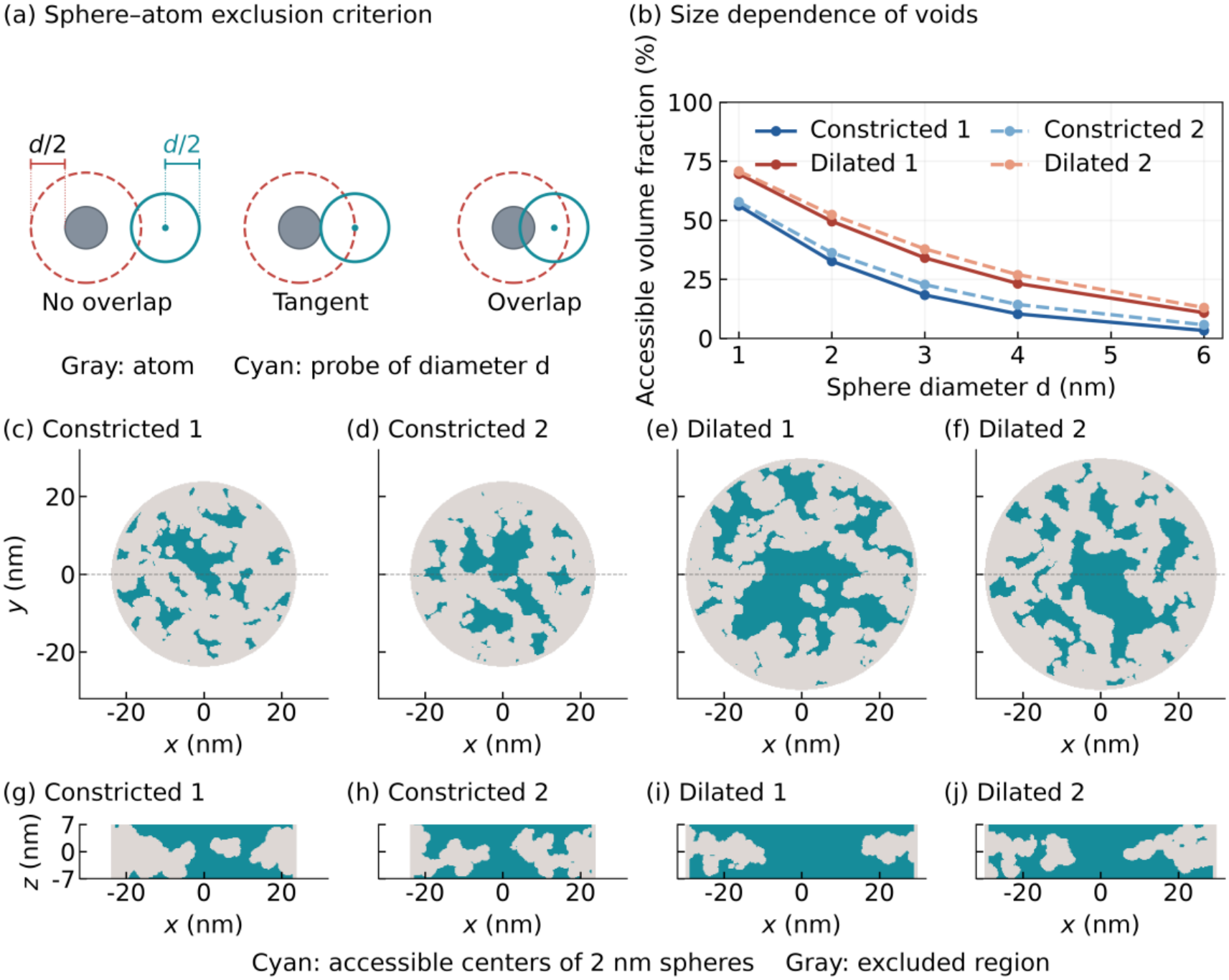
(color online) Size dependence and longitudinal distribution of voids between FG repeats. (a) Gray circles represent atomic van der Waals volumes, and cyan circles represent spherical probes of diameter *d*. Red dashed circles indicate the exclusion boundaries for probe centers, obtained by expanding the atomic surfaces outward by *d*/2. The radial gap from the gray surface to the dashed boundary equals the probe radius, *d*/2. Both nonoverlapping and tangent configurations are classified as accessible. (b) Geometrically accessible volume fractions averaged over 50 frames sampled every 2 ns. Calculations are performed on all-atom conformations using the nonoverlap criterion for spherical probes described in Ref. [32], with Bondi radii of 0.170, 0.155, 0.152, and 0.180 nm for C, *N*, O, and S, respectively.^[33]^ (c)–(f) Transverse sections at *z* = 0. (g)–(j) Longitudinal sections at *y* = 0 from the same conformations, with their positions indicated by dashed lines in the transverse sections. All sections are obtained from conformations at 75 ns using a probe diameter of 2 nm. Cyan denotes positions accessible to probe centers, and gray denotes excluded positions. The plotting grid spacing is 0.25 nm. Axial profiles of the accessible area fraction are shown in Fig. S2. The grid spacing is 0.5 nm. Probe centers are tested within *r* < 23.8 nm for the constricted state and *r* < 29.8 nm for the dilated state, with −7 ≤ *z* ≤ 7 nm. Probes are required not to overlap the van der Waals volumes of protein heavy atoms or cross the lateral boundary.

Positions geometrically accessible for a 2 nm sphere are found near the channel center and between the FG repeats. Both transverse and longitudinal sections show a wider central void in the dilated state (Figs. 3(c)–3(j)). The time-averaged cross-sectional accessible area fraction is lower near the central plane of the inner ring and increases toward the either side (Fig. S2). For the 4 nm sphere, the time-averaged accessible area fractions at *z* = 0 are 2.3% and 4.2% in the constricted state and 9.8% and 7.6% in the dilated state. Thus, even at this relatively restrictive central cross-section, the dilated state retains more geometrically accessible space for these spheres.

Winogradoff *et al.* relate instantaneous voids between FG repeats to the size dependence of passive transport of globular proteins. The spherical probes used in their study to approximate the sizes of thioredoxin and hemoglobin have diameters of approximately 3.1 and 6.0 nm, respectively,^[32]^ comparable in scale to the 1–6 nm diameters examined here. The higher geometrically accessible volume and central cross-sectional area fractions in the dilated state indicate reduced local geometric exclusion for probes of the same diameter. However, the model includes only a subset of inner-ring FG repeats, and the present analysis does not evaluate continuous three-dimensional pathways through the pore or an effective potential of mean force across it. These results therefore describe only the local geometric exclusion of spherical probes by the sampled conformations of the FG repeats and do not directly establish pathway connectivity, free-energy barriers, or transport rates for the complete NPC.

### 3.2. Radial distributions and chain sizes of FG repeats

The four types of FG repeats exhibit distinct radial distributions. The residue densities of Nup54N and Nup58C are concentrated mainly near the anchor sites, whereas Nup58N and Nup62N extend toward the channel center, spanning a broader radial range (Figs. 4(a)–4(d)). The composition of the radial bins further shows that the innermost bin (0 ≤ *u* < 0.2) is dominated by Nup62N, with most of the remaining residues contributed by Nup58N (Figs. 4(e)–4(h)). The proportions of Nup54N and Nup58C increase toward the anchor sites. Residues in the central region mainly come from the two longer FG repeats, whereas all four types of FG repeats contribute near the anchor sites.

**Fig. 4.**
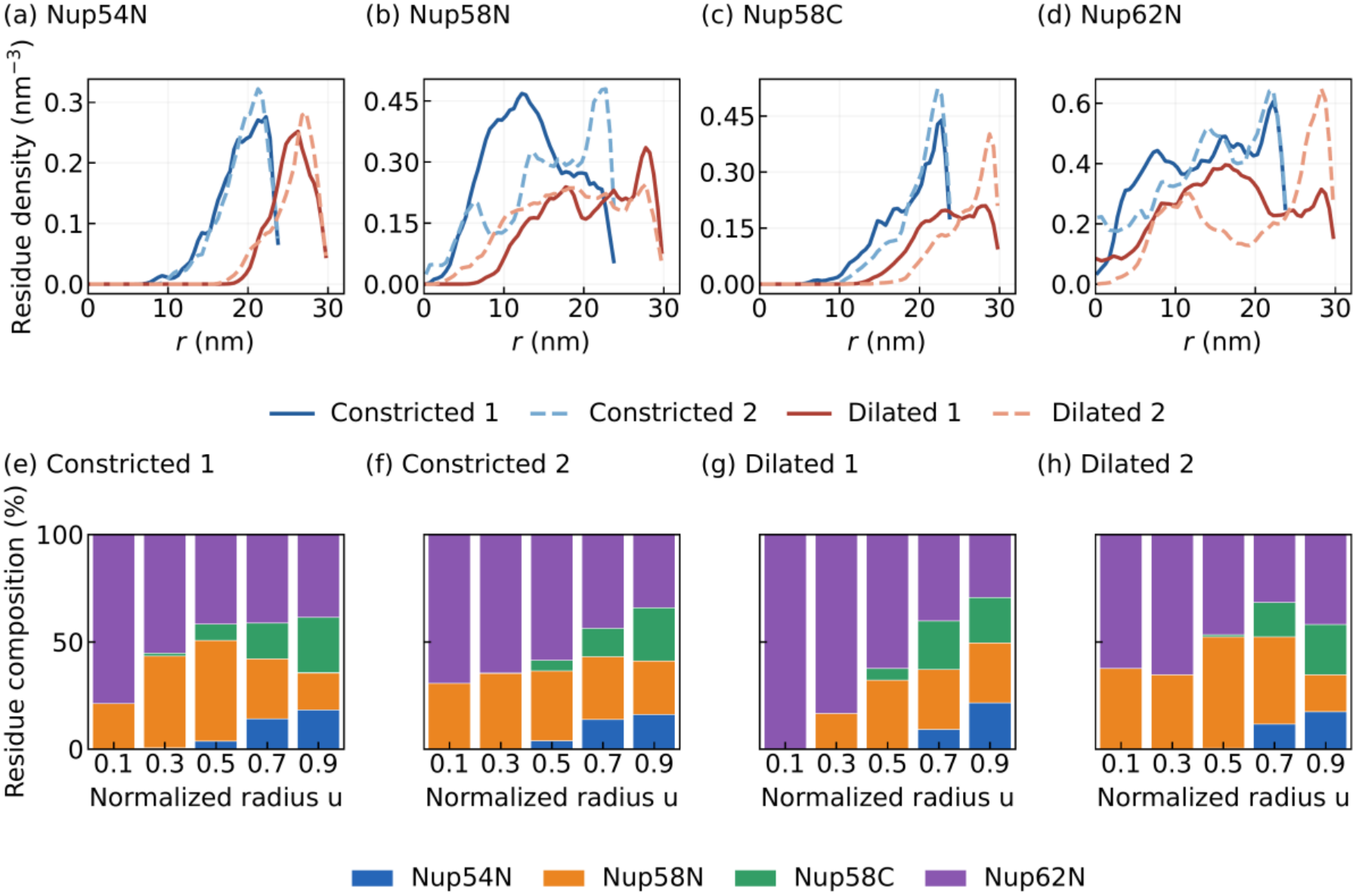
(color online) Radial residue densities and composition of the four types of the FG repeats. (a)–(d) Radial profiles for Nup54N, Nup58N, Nup58C, and Nup62N, respectively. For −7 ≤ *z* < 7 nm, radial residue density equals the number of Cα atoms in each cylindrical shell divided by its volume. (e)–(h) Residue composition in radial bins for Constricted 1, Constricted 2, Dilated 1, and Dilated 2, respectively, where *u* = *r*/*R*_ref_ and *R*_ref_ is the corresponding reference radius. The bin width is 0.2, and the x-axis labels indicate bin centers. Each colored bar segment represents the time-averaged residue count for one type of the FG repeat as a percentage of the summed time-averaged residue counts of all four types within that bin. Internal distances, half-chain *R*_g_ values, and representative Nup62N conformations are shown in Fig. S3.

Nup58N and Nup62N have larger mean *R*_g_ values than the other two FG repeats, with Nup62N exhibiting the largest *R*_g_. The mean *R*_g_ of Nup58N is 4.25 nm in the constricted state and 4.84 nm in the dilated state, and the corresponding values for Nup62N are 5.22 and 5.96 nm. Both types of the FG repeats have larger mean *R*_g_ in the dilated state (Table 2). All four types of the FG repeats exhibit larger mean *R*_g_ values in the multichain systems than in their respective single-chain references.

**Table 2.**
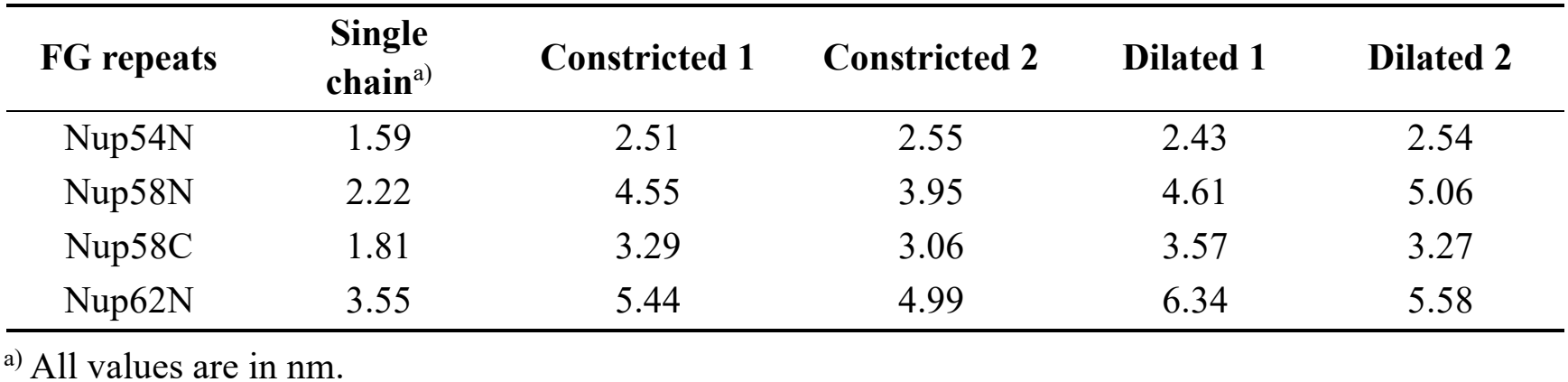
Mean *R*_g_ values in the single-chain and multichain systems.

The internal root-mean-square distance *R*(*s*) is used to compare the spatial separation of residue pairs separated by *s* positions along the sequence:

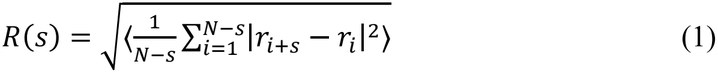

Here, *N* is the number of residues in the chain of FG repeats, ***r****_i_* is the position vector of the Cα atom of residue *i*, *s* is the sequence separation, and angle brackets denote averaging over the trajectory and copies of the same type of the FG repeat.

At small sequence separations, the *R*(*s*) curves for the multichain and single-chain systems are relatively similar. At larger sequence separations, *R*(*s*) is greater in the multichain systems, indicating that residue pairs distant along the sequence are also more widely separated in space (Figs. S3(a)–S3(d)). The representative Nup62N conformation from the single-chain simulation is relatively compact, whereas those from the multichain systems have a greater spatial extent (Fig. S3(e)).

When each chain of FG repeats is divided into two halves containing equal numbers of residues, the tethered-end half has a larger mean *R*_g_ than the free-end half for all four types of the FG repeats in both states. This difference is more pronounced for Nup58N and Nup62N. Both halves of all four types of the FG repeats have larger mean *R*_g_ values in the multichain environment than in their respective single-chain references (Fig. S3(f)). For Nup62N, the tethered-end half has a larger mean *R*_g_ than the free-end half in the single-chain reference and in both multichain states. Comparing the two multichain states, its tethered-end half has mean *R*_g_ values of 3.72 and 4.18 nm in the constricted and dilated states, respectively, whereas the corresponding values for the free-end half are 3.38 and 3.34 nm. Thus, the larger mean size in the dilated state is mainly reflected in the tethered-end half, while the free-end half has a similar mean size in the two states. In simulations of Nsp1-functionalized nanopores, Ananth *et al.* find that the C-terminal stalk region has an *R*_g_ approximately 30% larger than in isolation, whereas the *R*_g_ of the *N*-terminal head region is largely unchanged.^[34]^ Their head and stalk regions are defined according to Nsp1 sequence features, whereas the halves used here contain equal numbers of residues. Both studies nevertheless show that the extent of expansion varies along the FG repeats.

### 3.3. Contact analysis and major combinations of FG repeats

Compared with their respective single-chain references, all four types of the FG repeats have lower mean numbers of intrachain contacts in the multichain systems. They form numerous interchain contacts with neighboring FG repeats (Table S1). For example, the mean number of intrachain contacts per Nup62N chain is 556 in the single-chain reference and 332–352 in the multichain systems. Each Nup62N chain also participates in an average of 285–327 interchain contacts.

Coarse-grained simulations of the human Nup62–Nup58–Nup54 complex suggest that individual heterotrimers adopt more expanded conformations in a condensed environment than in dilute solution, and contacts between complexes primarily involve disordered regions.^[10]^ In the present study, we quantify intrachain and interchain contacts separately for each type of the FG repeats. Together with the *R*_g_ analysis, these results indicate that, in both multichain states, larger dimensions of the FG repeats and fewer intrachain contacts relative to the single-chain references coexist with numerous interchain contacts (Table 2 and Table S1). Comparing the two multichain states, all the FG repeats have lower mean numbers of interchain contacts in the dilated state, whereas intrachain contacts do not decrease in parallel (Table S1).

Nup58N–Nup62N has the highest mean number of interchain contacts among all the pairs of the FG repeats: 3993 and 4051 pairs in the constricted state, and 3289 and 3103 pairs in the dilated state (Fig. 5(a)). Nup58C–Nup62N also forms many interchain contacts, indicating that both Nup58N and Nup58C contribute to interchain contacts with Nup62N. Contacting Nup58N–Nup62N chain pairs are observed at multiple angular positions around the annular tethering region (Figs. 5(b)–5(e)). Labokha *et al.* constructed tandem fusions of the FG and FG-like domains of *Xenopus laevis* Nup62, Nup54, and Nup58.^[35]^ They have found that the resulting hydrogels exclude inert proteins more effectively than hydrogels formed from the corresponding individual domains, which indicate that combining these FG and FG-like domains in a tandem construct can enhance inert-protein exclusion in vitro. Here, we quantify interchain contacts for different pairs of the FG repeats, and provide complementary structural information on the contributions of different FG repeats within the inner-ring FG network and their dependence on the inner-ring geometry.

**Fig. 5.**
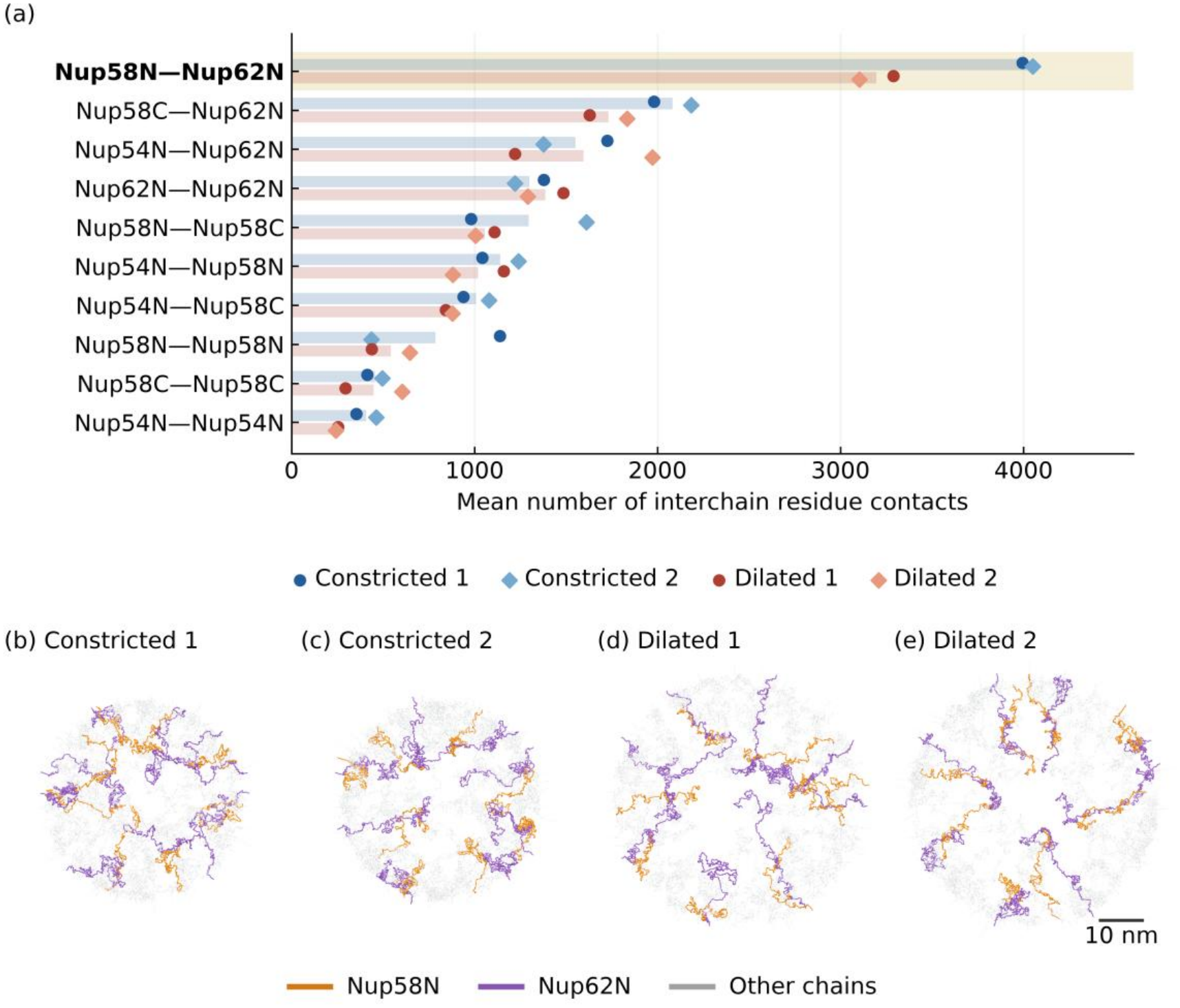
(color online) Interchain contacts by pairs of the FG repeats. (a) Mean numbers of interchain contacts for ten pairs of the FG repeats. Each point represents the average over 1000 frames from one trajectory. The pale blue and pink bars show the means of the two trajectories in the constricted and dilated states, respectively. Yellow shading highlights Nup58N–Nup62N, the pair with the highest mean number of interchain residue contacts in all four trajectories. The four marker colors identify Constricted 1, Constricted 2, Dilated 1, and Dilated 2. (b)–(e) Views of Constricted 1, Constricted 2, Dilated 1, and Dilated 2, respectively, along the nucleocytoplasmic transport axis. In each system, eight contacting Nup58N–Nup62N chain pairs are selected from multiple angular positions around the annular tethering region. Selected Nup58N and Nup62N chains are shown in orange and purple, respectively, and all the other chains are gray. Dots mark the Cα atoms of residues involved in contacts between the selected chain pairs.

### 3.4. Amino acid composition of contacts

Thr, Ala, Gly, and Ser are abundant in the four types of the FG repeats and participate in many interchain contacts. Phe accounts for 7.4% of all residues and contributes 11.1%–11.8% of all interchain contacts. The fraction of interchain contacts contributed by Leu also exceeds its sequence fraction (Fig. 6(a)). In simulations of yeast FG nucleoporin condensates, Dekker *et al.* have found that Phe and Leu remain prominent contributors to intermolecular contacts after correction for residue abundance.^[36]^ Qualitatively similar contact patterns are observed in our simulations of disordered FG repeats in the human inner ring.

**Fig. 6.**
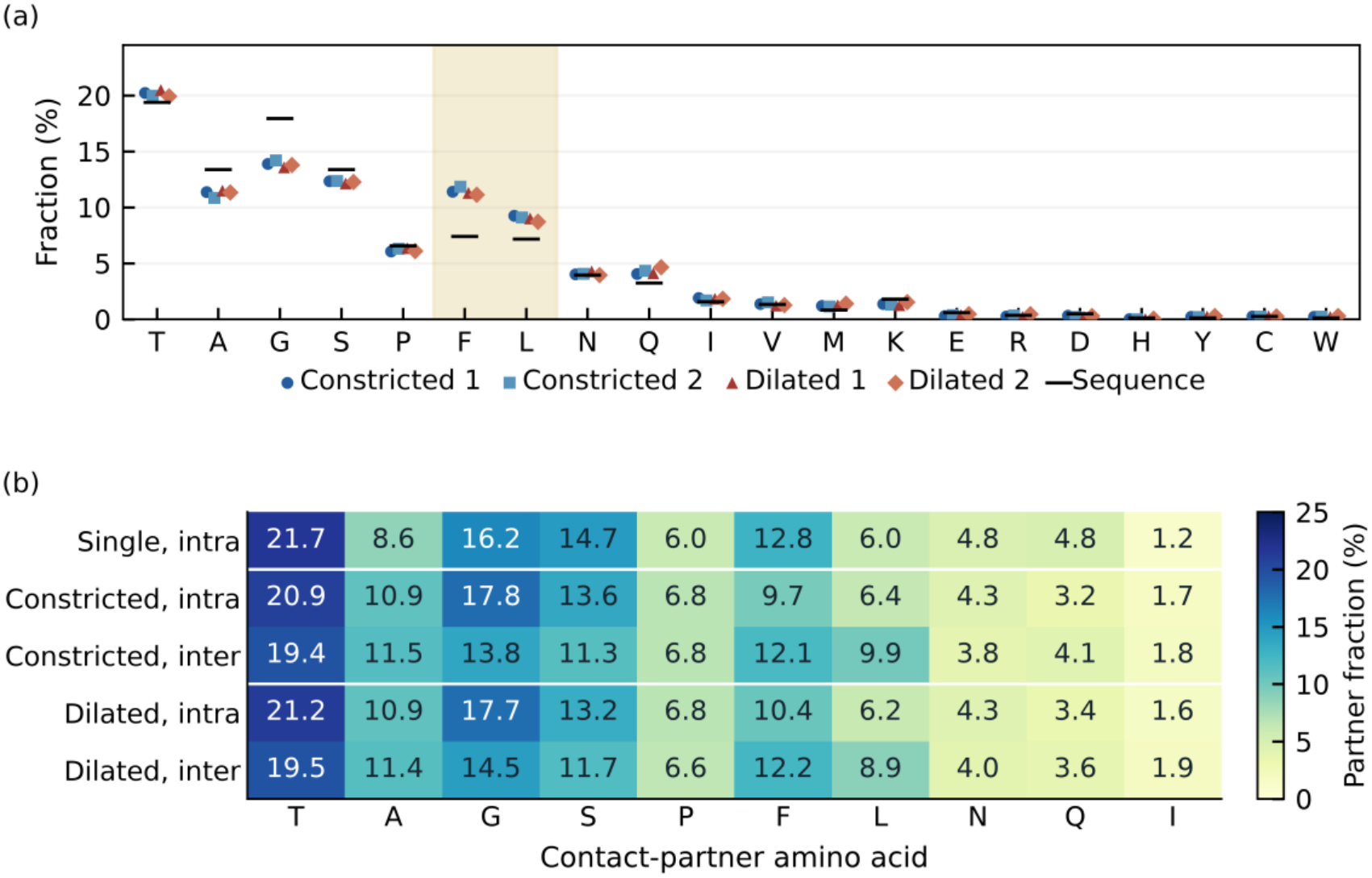
(color online) Amino acid composition of interchain contacts. (a) Black ticks indicate sequence fractions, and colored points indicate the fraction of all interchain contacts contributed by each residue type. Phe and Leu are highlighted in pale yellow. (b) For each system, Phe contact-partner counts from the four types of FG repeats were combined. The heat map shows 10 of the 20 amino acid types. Each percentage is calculated using all Phe contact partners in the corresponding row. For example, a Phe–Phe pair contributes one Phe partner to each of the two Phe residues, whereas a Phe–Leu pair contributes one Leu partner to the Phe-centered count. For the multichain systems, partner counts from the two trajectories of each state are first averaged, and partner compositions are then calculated from these averaged counts. For the single-chain references, partner counts are pooled across the four types of FG repeats. Abundance-corrected contacts and local conformations are shown in Fig. S4.

Among the interchain contact partners of Phe, Thr contributes the largest fraction, 19.4% in the constricted state and 19.5% in the dilated state (Fig. 6(b)), close to its sequence fraction of 19.4%. The fractions of Ala, Gly, and Ser are 11.5%, 13.8%, and 11.3% in the constricted state and 11.4%, 14.5%, and 11.7% in the dilated state, all below their respective sequence fractions of 13.4%, 17.9%, and 13.4%. Among the Phe contact partners, Phe accounts for 12.1% and 12.2% in the constricted and dilated states, respectively, both higher than its sequence fraction of 7.4%. The corresponding fractions of Leu are 9.9% and 8.9%, both higher than its sequence fraction of 7.2%. In both multichain states, Phe–Phe and Phe–Leu pairs each account for a larger fraction of interchain Phe contacts than that of intrachain Phe contacts (Fig. 6(b)). After Nup58N–Nup62N contacts are corrected for residue abundance, Phe–Phe and Phe–Leu contacts retain relatively high corrected values (Figs. S4(a)–S4(d)).

The local conformations show Phe aromatic rings are in close proximity to the Thr methyl groups, other Phe aromatic rings, and the aliphatic side chains of Leu (Figs. S4(e)–S4(g)). Using NOESY measurements on a synthetic sequence containing regular GLFG repeats derived from Nup98, Najbauer *et al.* detected spatial proximity between Phe aromatic rings and both Thr methyl groups and Leu aliphatic groups. Their mutational experiments also demonstrate the importance of Phe and Leu for cohesion in that system.^[37]^ Here, we examine naturally occurring FG repeats of human inner-ring nucleoporins. Contact analyses show that the fractions of interchain contacts contributed by Phe and Leu exceed their sequence fractions in both the constricted and dilated states (Fig. 6), indicating that these two residue types make comparatively prominent contributions to contacts within the FG network.

## 4. Conclusions and outlook

Using all-atom MD simulations, we compared the FG repeats of Nup54, Nup58, and Nup62 in models of the constricted and dilated inner ring of the human NPC, with single-chain simulations of the four types of FG repeats as references. The dilated state exhibits a wider central low-density region, lower peaks in radial mass concentration, and higher geometrically accessible volume fractions over the probe-size range examined. Nup58N and Nup62N cover relatively broad radial ranges. On average, both FG repeats adopt more extended conformations in the dilated state than in the constricted state. Half-chain analysis indicates that, for all four types of the FG repeats in the both multichain states, the tethered-end half has a larger mean *R*_g_ than the corresponding free-end half.

Relative to their respective single-chain references, the FG repeats in the multichain systems exhibit larger chain sizes and fewer intrachain contacts, and form contacts with neighboring FG repeats. Mean interchain contacts are less in the dilated state for all four types of the FG repeats, and Nup58N–Nup62N has the highest mean number of interchain contacts in both states. The fractions of interchain contacts contributed by Phe and Leu exceed their respective sequence fractions. Among the residue types examined for Nup58N–Nup62N contacts, Phe–Phe and Phe–Leu have relatively high contact values after correction for residue abundance. The state comparison thus shows lower intrapore density and fewer interchain contacts in the dilated state, together with relatively high contact participation by Phe and Leu in both states.

In both states, Nup58N and Nup62N together account for most residues near the pore axis, whereas Nup54N and Nup58C are concentrated near the anchor sites. This difference in radial distribution is consistent with the spatial heterogeneity proposed in the forest model. The larger mean *R*_g_ of the tethered chains relative to their single-chain references are compatible with the chain extension expected in a polymer brush. The enrichment of Phe and Leu in interchain contacts identifies residues that may contribute to the cohesion between FG repeats proposed in the selective phase model. Taken together, the three barrier models offer complementary descriptions of FG organization in the simulated inner ring.

Within this scope, and with chain numbers and sequence compositions held constant, we compare the spatial distributions, chain sizes, and contact patterns of FG repeats in the constricted and dilated inner-ring models while retaining atomic details of contacts. These results provide a structural reference for further studies of the relationships among different FG repeats and their roles in transport.

For each of the constricted and the dilated states, we analyzed two 100 ns multichain simulation trajectories of the FG repeats in the inner ring. The results describe structural differences within the specified models and sampling window, and long-term equilibrium distributions and force-field dependence require further investigation. The models focus on the disordered FG repeats of three inner-ring nucleoporins and approximate the scaffold environment using anchor sites and confinement potentials. Other FG components, nuclear transport receptors, and cargoes remain to be incorporated. Void statistics describe the size dependence of steric exclusion, while actual transport rates and selectivity still require assessment through direct transport simulations and experiments. Such studies could clarify how the spatial distribution of FG repeats contributes to the selective permeability of the nuclear pore in the constricted and dilated states.

## Supplementary material

Sequences of the four types of FG repeats (Fig. S1), axial profiles of the area fraction accessible to spherical probes (Fig. S2), chain sizes and representative Nup62N conformations (Fig. S3), abundance-corrected contact maps and examples of contacts between Nup58N and Nup62N (Fig. S4). Table S1 gives the mean numbers of intrachain and interchain contacts per chain.

## Acknowledgment

This work is supported by the National Key Research and Development Program of China (Grant No. 2021YFA1301504), the National Natural Science Foundation of China (Grant No. 32671648), and the Fundamental and Interdisciplinary Disciplines Breakthrough Plan of the Ministry of Education of China (JYB2025XDXM502). The Supercomputing Center of USTC provides computer resources for this project, and we are grateful to Mr. Yundong Zhang for technical supports.

