## Supplementary Material for "Spatial distribution of FG repeats in the inner ring of the nuclear pore complex studied by molecular dynamics simulations"


Xuyuan Bao (鲍徐渊), Guanglin Chen (陈光临), Ding Liu (刘丁), Zhiyong Zhang (张志勇)†

*Department of Physics and Anhui Center for Fundamental Science in Theoretical Physics, University of Science and Technology of China, Hefei 230026, China*

† Corresponding author. E-mail: zzyzhang@ustc.edu.cn


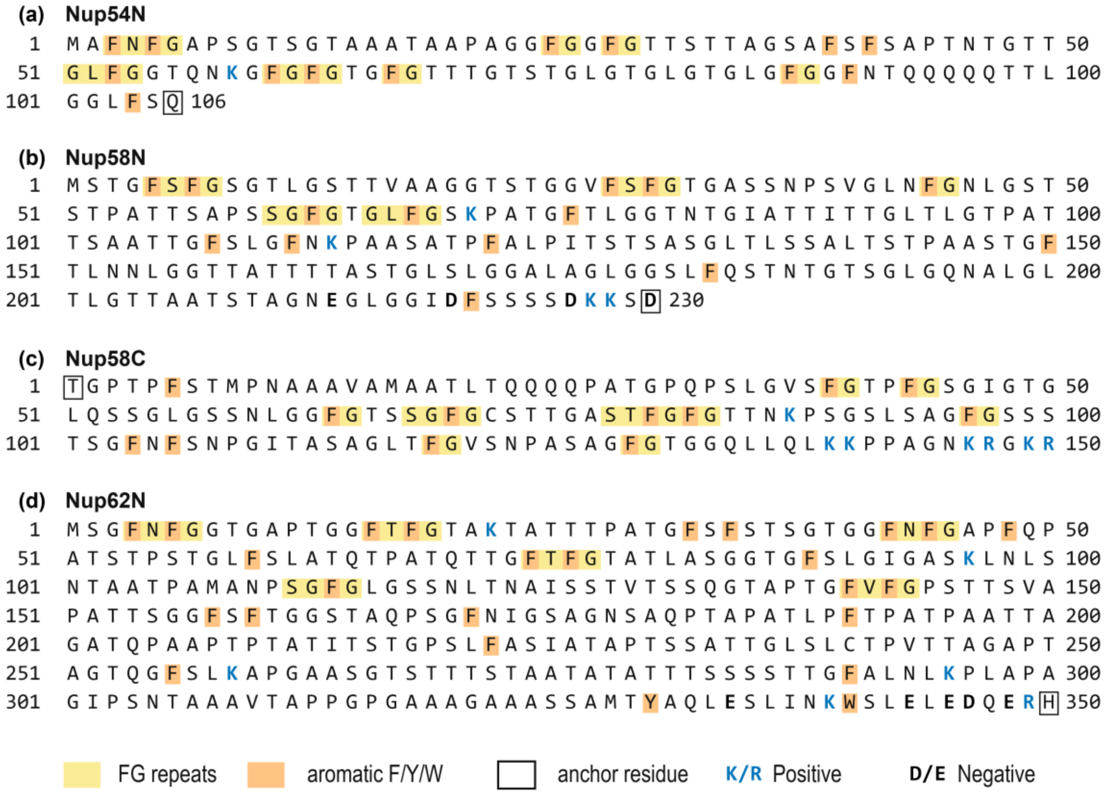


**Fig. S1.** Amino acid sequences of the four types of human FG repeats used in the MD simulations. Panels (a)–(d) show Nup54N, Nup58N, Nup58C, and Nup62N, respectively. Numbering starts at 1 within each chain. For Nup58C, positions 1–150 correspond to residues 450–599 of full-length Nup58 (Table 1). Yellow shading marks FG repeats, and orange shading marks aromatic residues (F, Y, W). Blue letters denote the positively charged residues K and R. Bold black letters denote the negatively charged residues D and E. Boxes mark the residues whose $C\alpha$ atoms were tethered: Nup54N Q106, Nup58N D230, Nup58C T1, and Nup62N H350.

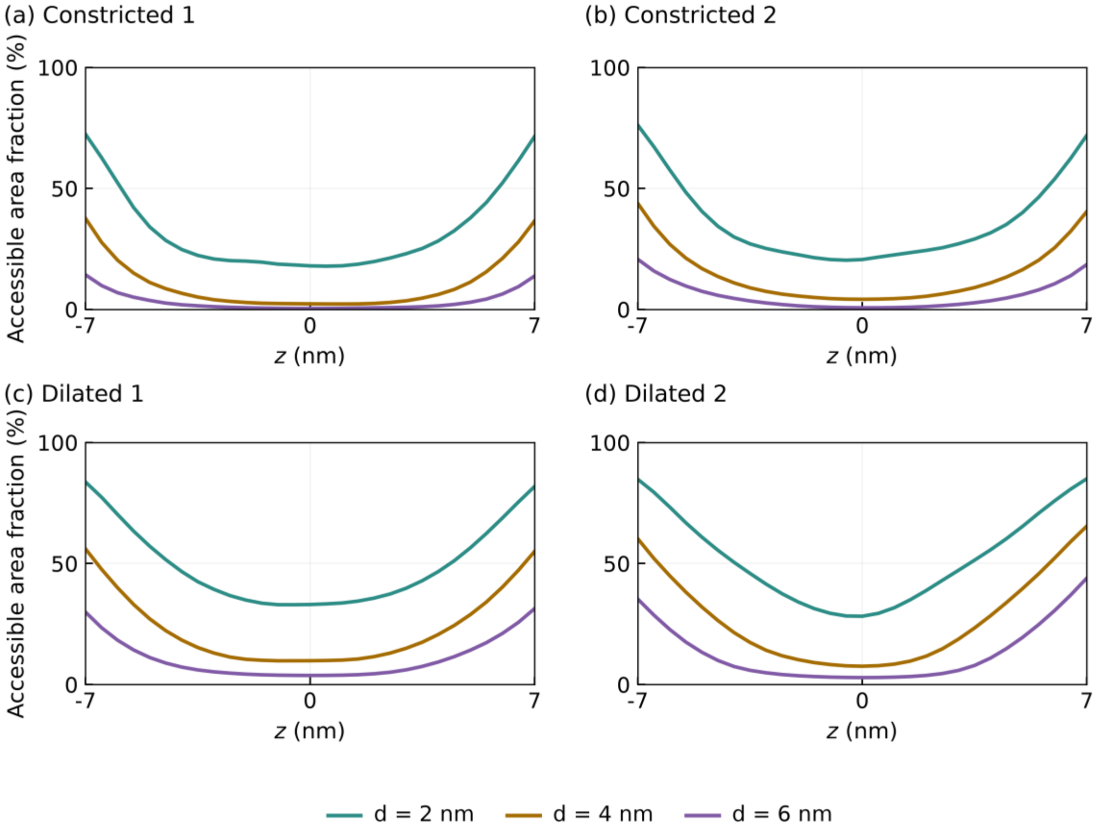


**Fig. S2.** Axial profiles of the accessible area fraction. Panels (a)–(d) show Constricted 1, Constricted 2, Dilated 1, and Dilated 2, respectively. Each panel shows time-averaged cross-sectional accessible area fractions for probe diameters of 2, 4, and 6 nm, respectively. For each $z$ section, the number of grid points satisfying the nonoverlap criterion was divided by the total number of grid points in that section, and the resulting fractions were averaged over 50 frames. The grid spacing was 0.5 nm. Probe centers were tested within $r < 23.8$ nm for the constricted state and $r < 29.8$ nm for the dilated state, with $-7 \leq z \leq 7$ nm. Probes were required not to overlap the van der Waals volumes of protein heavy atoms or cross the lateral boundary.

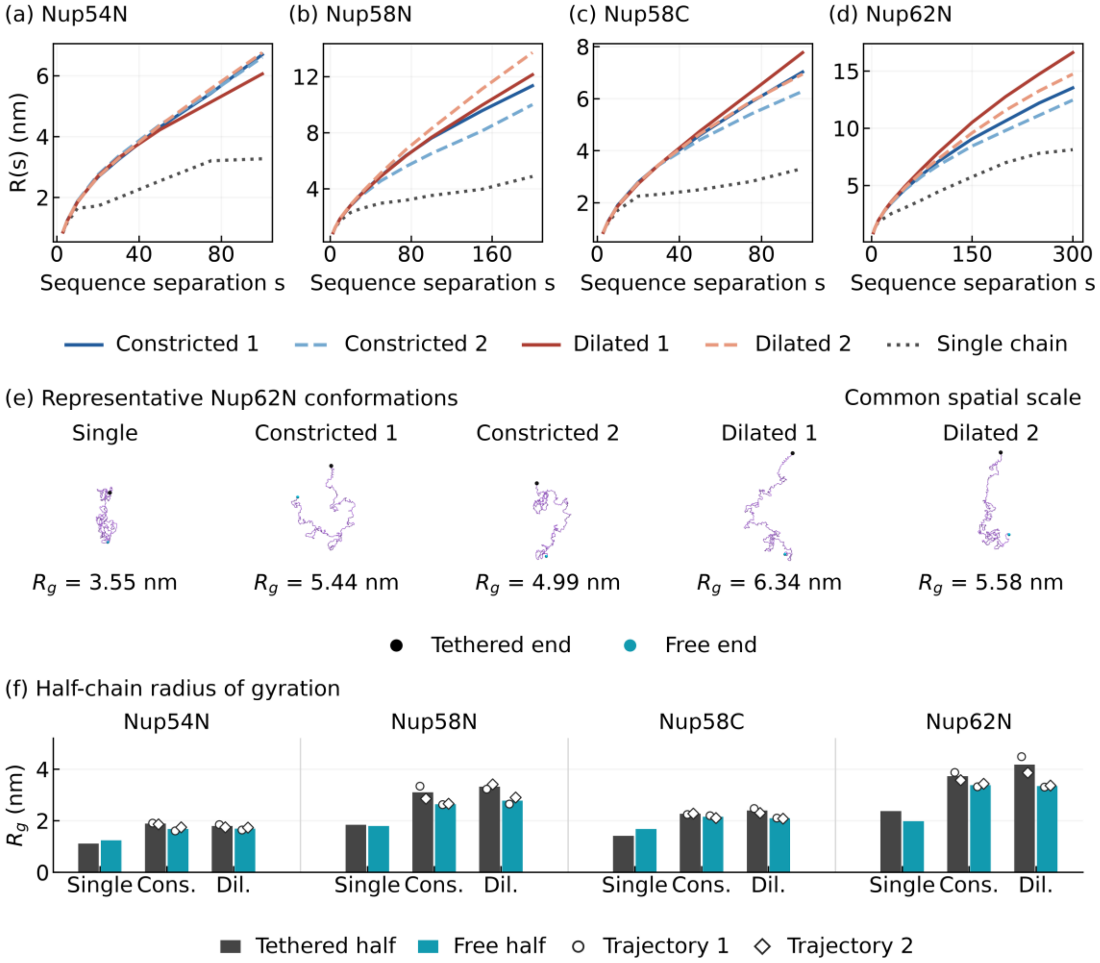



**Fig. S3.** chain sizes and representative Nup62N conformations. (a)–(d) Internal root-mean-square distances $R(s)$ for Nup54N, Nup58N, Nup58C, and Nup62N, respectively. Gray dotted curves denote the single-chain references, and blue and red curves denote the constricted and dilated states, respectively. Solid and dashed curves distinguish the two trajectories within each state. (e) Representative Nup62N conformations for the single-chain reference, Constricted 1, Constricted 2, Dilated 1, and Dilated 2. Each conformation was selected to have an $R_g$ closest to its corresponding mean. Black and cyan spheres indicate the tethered and free ends, respectively. (f) Mean Cα $R_g$ values of the tethered-end and free-end halves, each containing half the residues in the corresponding chain of FG repeats. Bar heights denote state averages, and circles and diamonds show the results from the individual trajectories.

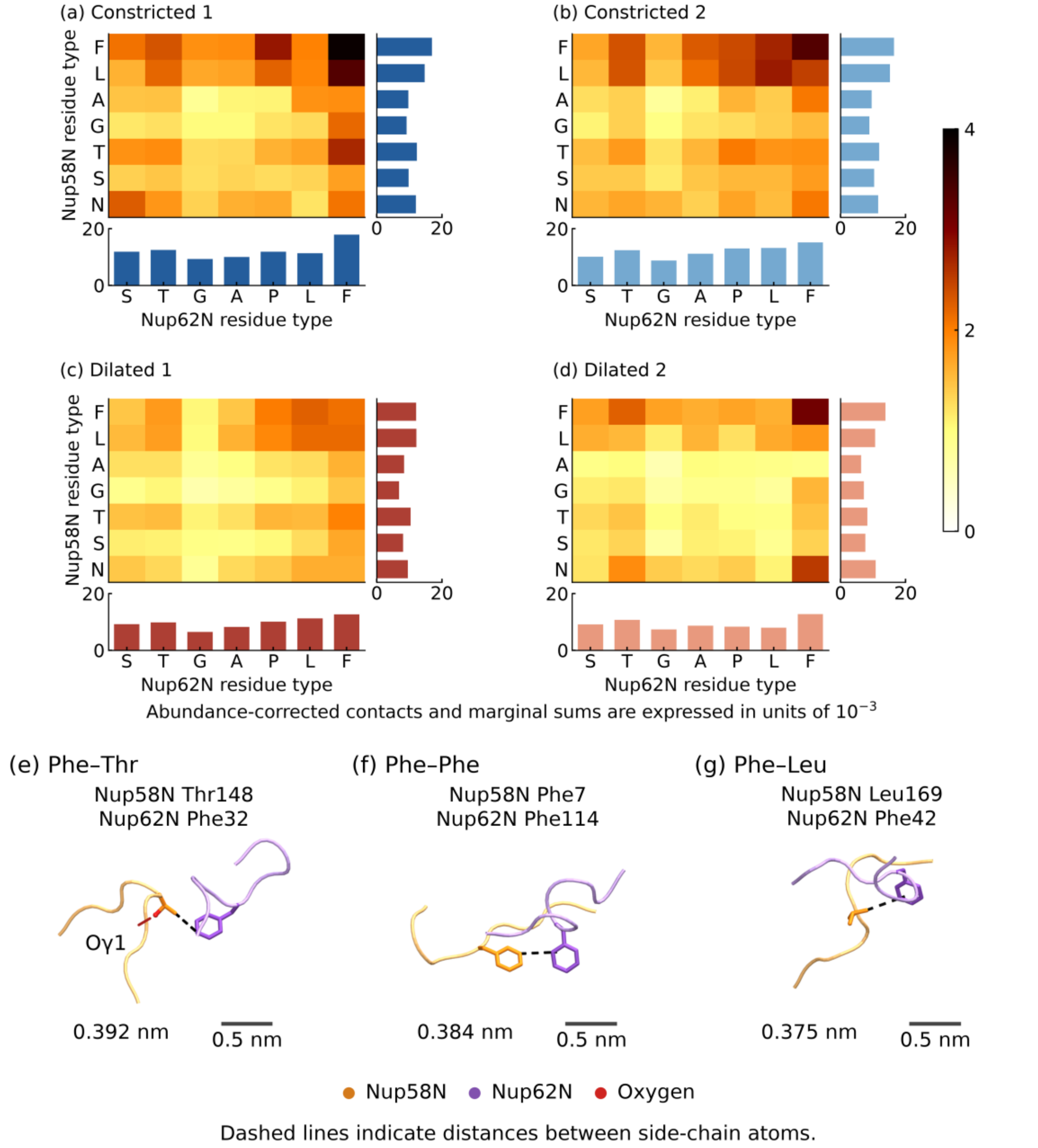



**Fig. S4.** Amino acid contacts between Nup58N and Nup62N. (a)–(d) Abundance-corrected Nup58N–Nup62N contact values for Constricted 1, Constricted 2, Dilated 1, and Dilated 2, respectively. Following the residue-abundance-based comparison of contacts in Ref. [36] of the main text, each residue pair was counted once per frame. Mean contact-pair counts over 0–100 ns were first divided by the number of Nup58N chains (32) and then by the product of the numbers of the two residue types in their respective single-chain sequences. Each trajectory was sampled every 100 ps, yielding 1000 frames. Each axis shows the seven residue types whose abundance is at least 4% in the corresponding type of FG repeat. The bar plots below the maps show column sums over the displayed Nup58N residue types, and those on the right show row sums over the displayed Nup62N residue types. The color scale and bar-plot axes are expressed in units of $10^{-3}$. (e)–(g) Local conformations of Nup58N–Nup62N chain pairs shown in Fig. 5(e). Backbones are represented as smooth tubes along the $C\alpha$ path; each chain segment includes the target residue and four flanking residues on either side. Target side chains and $C\alpha$–$C\beta$ bonds are shown as sticks. Backbone and side-chain carbon atoms are colored by chain type, with Nup58N in orange and Nup62N in purple; oxygen atoms are red.

**Table S1.** Mean numbers of intrachain and interchain contacts per chain.

| FG repeats | Contact type | Single chain | Constricted 1 | Constricted 2 | Dilated 1 | Dilated 2 |
| --- | --- | --- | --- | --- | --- | --- |
| Nup54N | Intrachain | 177 | 95 | 86 | 99 | 93 |
| | Interchain | — | 138 | 144 | 116 | 132 |
| Nup58N | Intrachain | 394 | 205 | 216 | 214 | 207 |
| | Interchain | — | 259 | 243 | 201 | 196 |
| Nup58C | Intrachain | 257 | 132 | 132 | 133 | 136 |
| | Interchain | — | 148 | 183 | 130 | 154 |
| Nup62N | Intrachain | 556 | 336 | 345 | 332 | 352 |
| | Interchain | — | 327 | 314 | 285 | 296 |

Values are mean numbers of contacting residue pairs per chain. Contacts were defined by a minimum heavy-atom distance $\leq 0.45$ nm, with a sequence separation $\geq 3$ for intrachain contacts. Each interchain residue pair was counted once for each of the two participating chains. A dash indicates that interchain contacts are not applicable to a single-chain system.
